# Self-Healing Biohydrogen Production Overcomes Oxygen Sensitivity of Hydrogenase

**DOI:** 10.64898/2026.11.26.769497

**Authors:** Zhenyu Zhai, Han Zhang, Zhan Song, Wenjuan Shi, Zhihua Nie, Yifei Li, Yuzhen Zhang, Yi-Heng P. Job Zhang

## Abstract

Oxygen-induced deactivation is a formidable barrier to the practical deployment of hydrogenases, requiring strictly anaerobic operation. Here, we developed a self-healing strategy to overcome the O_2_ sensitivity of hydrogenases by coupling the H_2_ production with a rapid O_2_ reduction reaction. To demonstrate this strategy, we construct a minimal self-healing system, the glucose oxidase (GOX)-hydrogenase-catalase (GHC) system. Harnessing the dual activity of GOX, GHC system dynamically switches between an H_2_-production state and an O_2_-scavenging state. Under anaerobic conditions, GOX uses glucose-derived electrons to reduce methyl viologen (MV), and then hydrogenase uses the reduced MV to generate H_2_ at a productivity of 1.6 mmol L^−1^ h^−1^. When there is O_2_, still using glucose-derived electrons, GOX switches to its natural activity to rapidly reduce O_2_, while catalase decomposes the byproduct H_2_O_2_, resulting in net O_2_ removal. Even when operated under air, GHC initiates H_2_ production without any anaerobic treatments. Furthermore, GHC repeatedly restores H_2_ production after three-time air-blowing challenges with 100% activity retention, demonstrating real self-healing rather than one-time O_2_ removal. Coupling a 25-mL GHC to an H_2_ fuel cell generates electricity of up to 2.83 V and 62.3 mW, energizing a LED light. This self-healing strategy provides a simple yet effective approach to overcome the O_2_ sensitivity of hydrogenases in applications.

## Introduction

Hydrogenases are among nature’s most efficient catalysts for reversible hydrogen conversion, offering a compelling biological route to sustainable hydrogen production.^1–3^ However, their practical deployment is constrained by extreme sensitivity to molecular oxygen (O_2_). Many hydrogenases are irreversibly inactivated by O_2_ through oxidative damage to their catalytic metallocentres.^4,5^ Consequently, hydrogenase-based processes are typically operated under strictly anaerobic conditions, requiring gloveboxes, inert-gas purging, and thoroughly degassed reagents.^6–9^ These requirements increase process complexity as well as energy and infrastructure costs, and become increasingly impractical for scale-up. Therefore, enabling hydrogenases to function in the presence of O_2_ remains a major challenge in transforming their exceptional catalytic performance into practical biohydrogen technologies.

Several strategies were developed to mitigate the O_2_ sensitivity of hydrogenases, but most target the enzyme itself. Naturally, O_2_-tolerant [NiFe]-hydrogenases rely on specialized proximal Fe-S clusters for O_2_ detoxification under microaerobic conditions.^10–12^ Certain [FeFe]-hydrogenases reversibly switch to an inactive but O_2_-protected state through a cysteine-mediated mechanism.^13–16^ Artificially, protein engineering was performed to find variants with improved O_2_ stability,^17–19^ while protein binders were designed to restrict O_2_ access to the H-cluster.^20^ Physical and chemical approaches have also been explored to protect hydrogenases, including enzyme encapsulation within redox-active matrices and reversible modification of the H-cluster using sulfide.^21–23^ However, these strategies generally involve trade-offs among O_2_ protection, catalytic activity, mass transfer, and operational complexity. Moreover, none has enabled hydrogenases to initiate H_2_ production directly in air. These limitations motivate a paradigm shift: rather than striving for O_2_-tolerant hydrogenases, could the reaction system rapidly eliminate O_2_ before the irreversible inactivation occurs?

Hydrogenase-based H_2_ production needs fuel substrates, such as glucose, as electron sources.^24,25^ For H_2_ production, the substrate-derived electrons are finally transferred to hydrogenases. If these electrons, termed as reducing equivalents, are redirected to drive the catalytic reduction of O_2_ to water, the reaction system can spontaneously eliminate O_2_ without additional O_2_ scavengers. On this basis, we anticipated a self-healing strategy: designing the reaction system to divert the reducing equivalents from H_2_ production to rapid O_2_ reduction (Figure 1A). If the O_2_ consumption outpaces the O_2_ replenishment, the reaction system can establish a dynamic anaerobic liquid environment that shields hydrogenases from O_2_-induced deactivation, without anaerobic operations or sacrificial O_2_ scavengers. With this idea in mind, we set out to construct a self-healing system to investigate whether hydrogenases can be protected. Rather than adding a separate O_2_-scavenging catalyst, we sought to design a minimal reaction system in which a single enzyme can act as an electron hub to regulate the system state (i.e., H_2_ production or O_2_ scavenging). However, identifying such a hub enzyme is challenging. O_2_-dependent oxidases are promising O_2_-scavenging tools, but as far as we know, they cannot cascade with hydrogenases.

**Figure 1.**
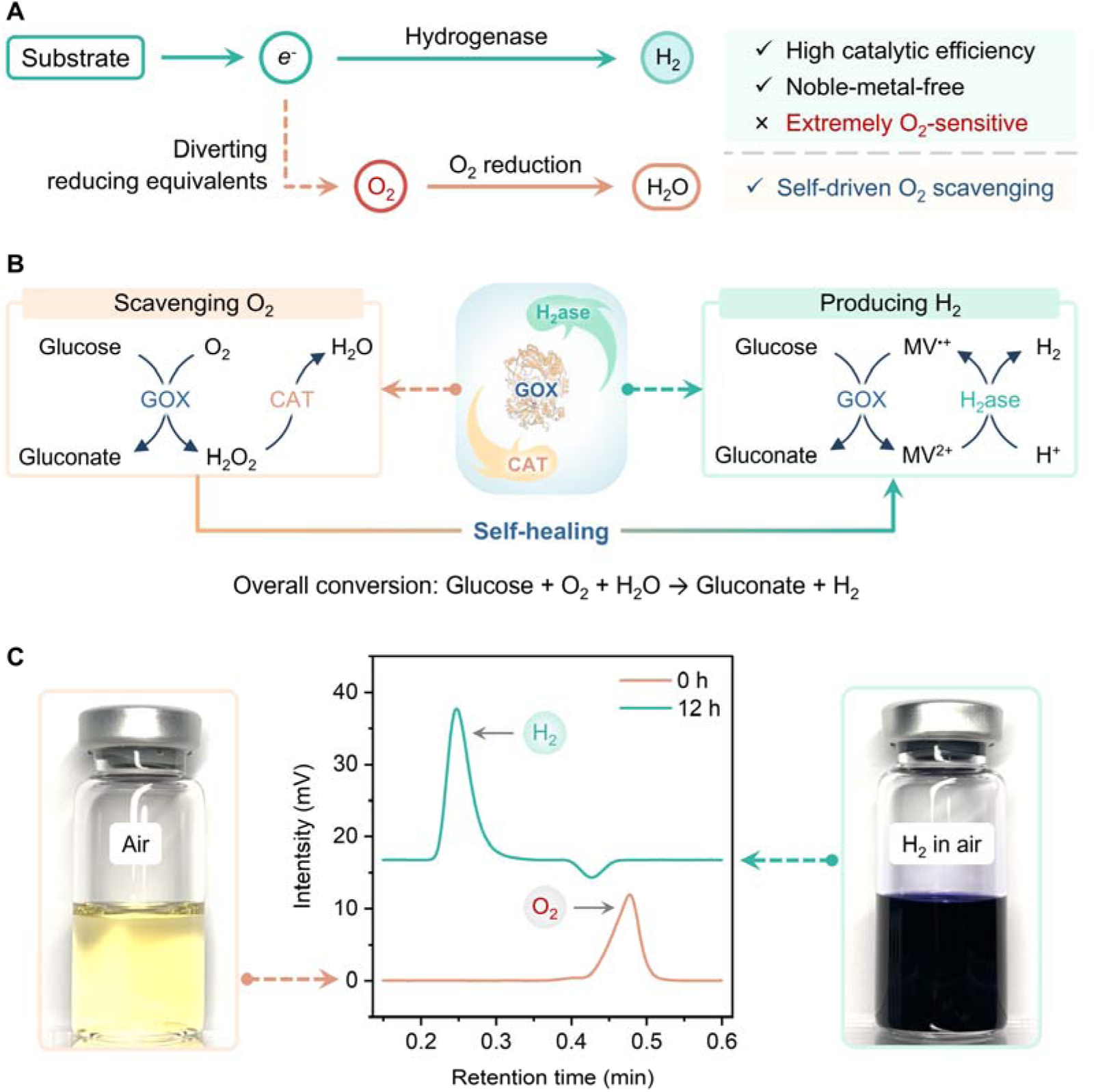
Self-healing strategy and the CHC system. (**A**) Schematic for the self-healing strategy. (**B**) Design of the glucose oxidase-hydrogenase-catalase (GHC) system. The GHC system dynamically switches between two functional states. Under anaerobic conditions, glucose oxidase (GOX) and hydrogenase (H_2_ase) are coupled to produce H_2_ from glucose. When there is O_2_, still using glucose, GOX switches to another activity and cascade with catalase (CAT) to scavenge O_2_. (**C**) Operation of the GHC system in ambient air. Photographs show the reaction mixture before and after reaction. Gas chromatography (GC) confirms the O_2_ removal and H_2_ evolution.

A clue toward realizing the minimal self-healing system arose while we were exploring glucose oxidase (GOX) as an O_2_-scavenging tool. GOX is conventionally regarded as using O_2_ as the terminal electron acceptor.^26,27^ Surprisingly, when GOX was incubated anaerobically with glucose and benzyl viologen (BV), the initially colorless solution gradually developed the characteristic blue-violet color of reduced BV (BV^•+^) (Figure S1). This observation reveals that GOX can transfer glucose-derived electrons to viologens in the absence of O_2_.^28,29^ On the other hand, viologens (especially methyl viologen) are well-known direct electron donors for hydrogenases. Using viologens as the electron medium, GOX could cascade with hydrogenases to produce H_2_. Together with its natural O_2_-dependent activity, GOX could be the electron hub that we were looking for.

In this study, we designed and constructed a minimal self-healing system, the GOX-hydrogenase-catalase (GHC) system (Figure 1B). Consistent with our expectations, GHC system can initiate H_2_ production even when operated in ambient air by spontaneously eliminating O_2_, with no need for gloveboxes, inert-gas purging, or sacrificial O_2_ scavengers (Figure 1C). After the proof-of-concept, we challenged the system by repeatedly blowing air into the solution to investigate whether the H_2_ production could recover and hydrogenase activity could be protected under these extreme conditions. Finally, we coupled the GHC system to a fuel cell and generate electricity to illuminate an LED, without any anaerobic handling. To our knowledge, this LED light is the first demonstration of hydrogenase application entirely without anaerobic equipment. Overall, self-healing is a realizable, simple yet effective strategy to overcome the O_2_ sensitivity of hydrogenases, potentially facilitating the practical application of these ultra-efficient and noble-metal-free biocatalysts.

## Results

### Design of the GHC system for self-healing biohydrogen production

To implement the self-healing strategy, we first sought enzymes capable of rapid O_2_ consumption. O_2_-dependent oxidases are attractive candidates for this purpose,^30–34^ and GOX is particularly suitable because of its high catalytic activity, commercial availability, and low cost.^35,36^ Yet, coupling GOX-catalyzed glucose oxidation to hydrogenase-catalyzed proton reduction presents an apparent O_2_ paradox. GOX requires O_2_ as the electron acceptor, whereas hydrogenases are highly sensitive to O_2_.^24,25^ However, the previously underexploited anaerobic activity of GOX with viologens provided a route to resolve this O_2_ paradox.

By harnessing the dual activity of GOX, we designed a GOX-hydrogenase-catalase (GHC) system (Figure 1B). Here GOX acts as an electron hub that redirects the glucose-derived electrons according to solution states (i.e., aerobic or anaerobic). As a result, GHC system dynamically switches between an H_2_-production state and an O_2_-scavenging state. Under anaerobic conditions, GOX oxidizes glucose while reduces methyl viologen (MV), and hydrogenase uses the reduced MV to produce H_2_. When there is O_2_, GOX switches to its natural activity – still oxidizes glucose but reduces O_2_ to H_2_O_2_, and CAT rapidly decomposes the H_2_O_2_, driving net O_2_ removal. Thus, the GHC system can spontaneously recover to the anaerobic H_2_-production state from O_2_ exposure. Due to the dual activity of GOX, the same electron source (i.e., glucose) can drive both O_2_ scavenging and H_2_ production, eliminating the need for additional sacrificial O_2_ scavengers. Notably, GOX and CAT have high catalytic activity, enabling rapid O_2_ scavenging. Given the low solubility of O_2_ (approximately 220 μM) and its slow dissolution rate, we believe the hydrogenase in GHC system can be protected even under O_2_ exposure.

### Breaking the O_2_ paradox between GOX and hydrogenase

With the design in place, we next investigated the with viologen-reduction activity of GOX (Figure 2A). Under a strictly anaerobic condition, GOX, glucose, and oxidized BV (BV^2+^) produced the reduced BV (BV^•+^), as indicated by the progressive increase in absorbance at 578 nm (Figure 2B). BV^•+^ formation required both GOX and glucose, demonstrating that glucose oxidation was coupled to viologen reduction in the absence of O_2_. GOX similarly reduced methyl viologen (MV), although at a lower rate (Figure S2).

**Figure 2.**
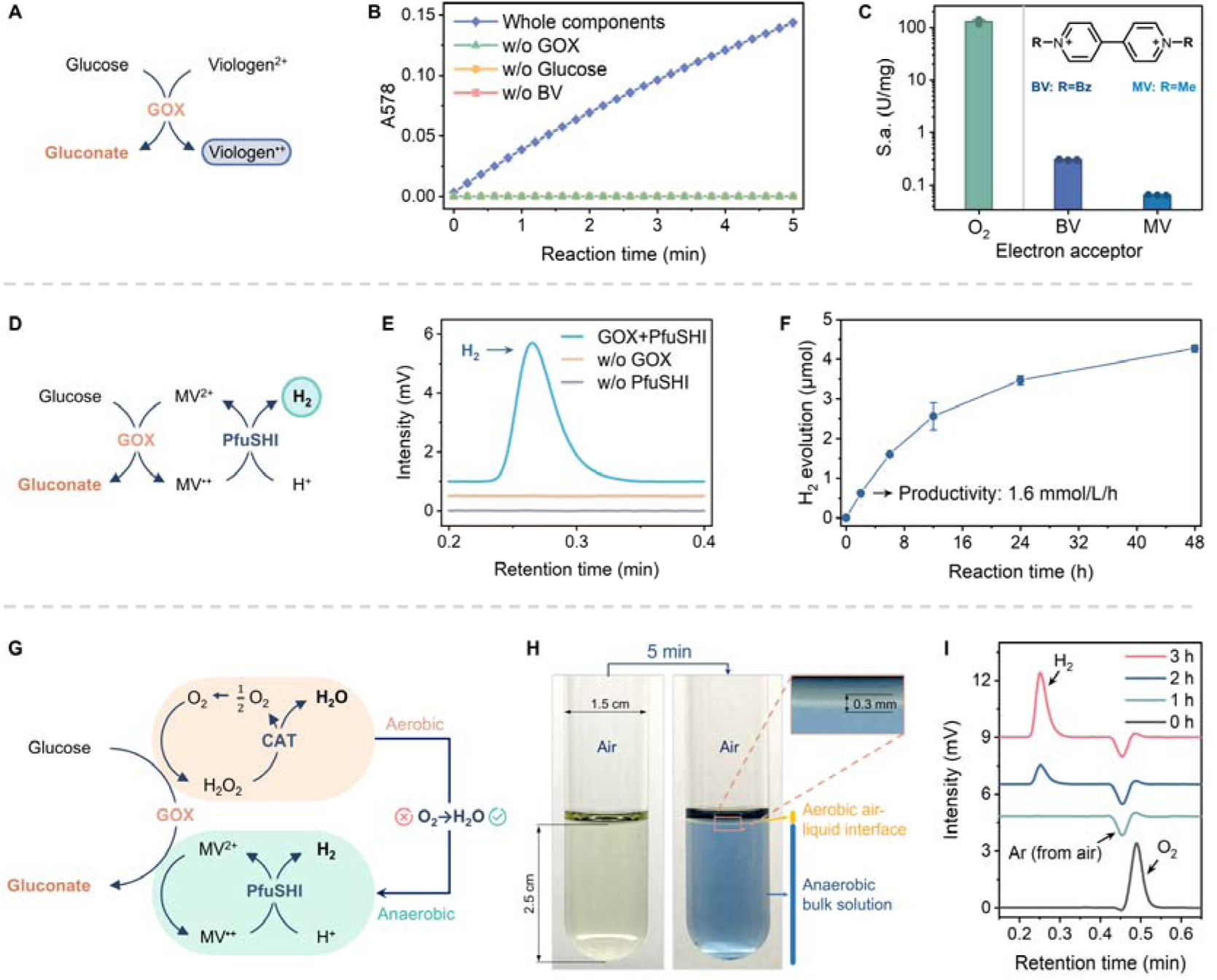
Construction of the GHC system. (**A**) Scheme of the hidden activity of GOX. GOX transfers glucose-derived electrons to oxidized viologens under anaerobic conditions, generating the corresponding reduced cationic radicals. (**B**) Spectrophotometric verification of the GOX-catalyzed BV^2+^ reduction. The assay of whole components contained GOX, glucose, and BV^2+^ in HEPES buffer (pH 7.5) The increase in absorbance at 578 nm (A578) reflected the formation of BV^•+^. (**C**) Specific activities of GOX with different electron acceptors, determined at 50 °C and pH 7.5. (**D**) Scheme of GOX-hydrogenase cascade for H_2_ production. Soluble [NiFe]-hydrogenase I from *Pyrococcus furiosus* (PfuSHI) was used. (**E**) Verification of the H_2_ production by GOX-PfuSHI cascade with GC. Reactions were performed in sealed vials under anaerobic conditions at 50 °C. (**F**) Time course of H_2_ production by GOX-PfuSHI cascade at 75 °C. (**G**) Scheme of the complete GHC system. (**H**) Visual demonstration of O_2_ scavenging by the GOX-CAT module. The bulk solution turns blue as O_2_ is scavenged and MV^2+^ is reduced to MV^•+^. (**I**) Verification of O_2_ removal and H_2_ production by the GHC system with GC. Reactions were performed in sealed vials containing 0.8 mL solution and 1.15 mL air headspace. Data in (C) and (F) are mean ± SD from triplicate experiments (n = 3).

The two viologens exhibited markedly different kinetic properties. GOX displayed a *K*_m_ value of 0.55 mM and a *k*_cat_ value of 0.33 s^−1^ toward BV^2+^ (Figure S3A), compared with a *K*_m_ of 14.45 mM and a *k*_cat_ of 0.08 s^−1^ toward MV^2+^ (Figure S3B). Accordingly, the specific activities of GOX with BV^2+^ and MV^2+^ were 0.3 and 0.1 U/mg, respectively, compared with 126.3 U/mg for its natural O_2_-reduction activity (Figure 2C).

Molecular docking and thermodynamic analysis provided further insight into the different behaviors of BV^2+^ and MV^2+^. BV^2+^ formed more extensive interactions within the GOX catalytic pocket (Figure S4), consistent with its lower *K*_m_. In contrast, MV exhibited a shorter apparent distance to the flavin cofactor (6.6 Å vs. 9.2 Å), which alone would be expected to favor faster electron transfer. Therefore, the lower experimental *k*_cat_ of MV^2+^ could not be explained by donor-acceptor distance. Thermodynamic analysis, based on the proposed two-step single-electron transfer mechanism, instead indicated a less favorable electron-transfer pathway for MV^2+^, consistent with its lower *k*_cat_ (Figure S5).

Next, we coupled GOX to the soluble [NiFe]-hydrogenase I from *Pyrococcus furiosus* (PfuSHI) (Figure 2D).^37^ Although GOX preferred BV^2+^, PfuSHI displayed a stronger catalytic preference for MV^•+^,^38^ leading us to select MV for the cascade. Under anaerobic conditions, the combination of GOX, MV^2+^, PfuSHI, and glucose produced H_2_, whereas omission of either GOX or PfuSHI abolished H_2_ formation (Figure 2E). The GOX-PfuSHI cascade reached an initial H_2_ productivity of 1.6 mmol L^−1^ h^−1^ under optimized conditions (Figure 2F). These results demonstrate the feasibility of the GOX-hydrogenase cascade, breaking the O_2_ paradox between their natural activities.

### Realization of the self-healing CHC system

As the anaerobic module established, we next aimed at integrating the aerobic module to complete the GHC system (Figure 2G). In the presence of GOX (0.1 mg/mL) and CAT, dissolved O_2_ was depleted to below 0.5 mg/L within 1 min, corresponding to 95.7% O_2_ removal (Figure S6). In the presence of MV^2+^, the solution naturally changed from yellow to the characteristic blue of the MV^•+^, providing a direct visual indication of an anaerobic state (Figure S7). In the absence of CAT, MV^2+^ reduction was slower and spatially heterogeneous (Figure S8), demonstrating that H_2_O_2_ decomposition is important for efficient O_2_ removal.^39^

The rapid O_2_-consumption rate of GOX-CAT cascade enabled the solution to maintain an anaerobic environment in direct contact with air. As shown in Figure 2H, the bulk solution became blue within minutes, whereas a thin yellow layer remained at the air-liquid interface. This spatial boundary indicates that O_2_ continued to enter the liquid from the air but was consumed before it could diffuse deeply into the solution, consistent with the expected behavior of the self-healing strategy.

Next, we tested the complete GHC system under an air headspace (Figure 2I). The O_2_ signal disappeared within 1 h, followed by progressive H_2_ accumulation. The initial delay in detectable headspace H_2_ is consistent with the reversible catalytic behavior of PfuSHI. ^40,41^ As illustrated in Figure S9, although the bulk liquid became anaerobic rapidly, H_2_ generated in deeper regions of the solution was consumed through the reverse hydrogenase reaction before sufficient net H_2_ accumulated in the headspace. Once O_2_ was depleted throughout the system, H_2_ accumulated progressively. Together, these results demonstrate the technical feasibility of implementing the self-healing strategy in the GHC system.

### Challenging the GHC system with repeated O_2_ intrusion

Beyond establishing an H_2_-production state from ambient air, we believe that the GHC system would establish the self-healing H_2_ production even after subsequent O_2_ intrusion (Figure 3A). We therefore challenged the system with deliberate re-oxygenation. The reaction was initiated directly under ambient air in a reactor containing 10 mL of solution and an 11 mL headspace. Following startup, the bulk solution rapidly became anaerobic and subsequently generated H_2_ (Figure 3B and C).

**Figure 3.**
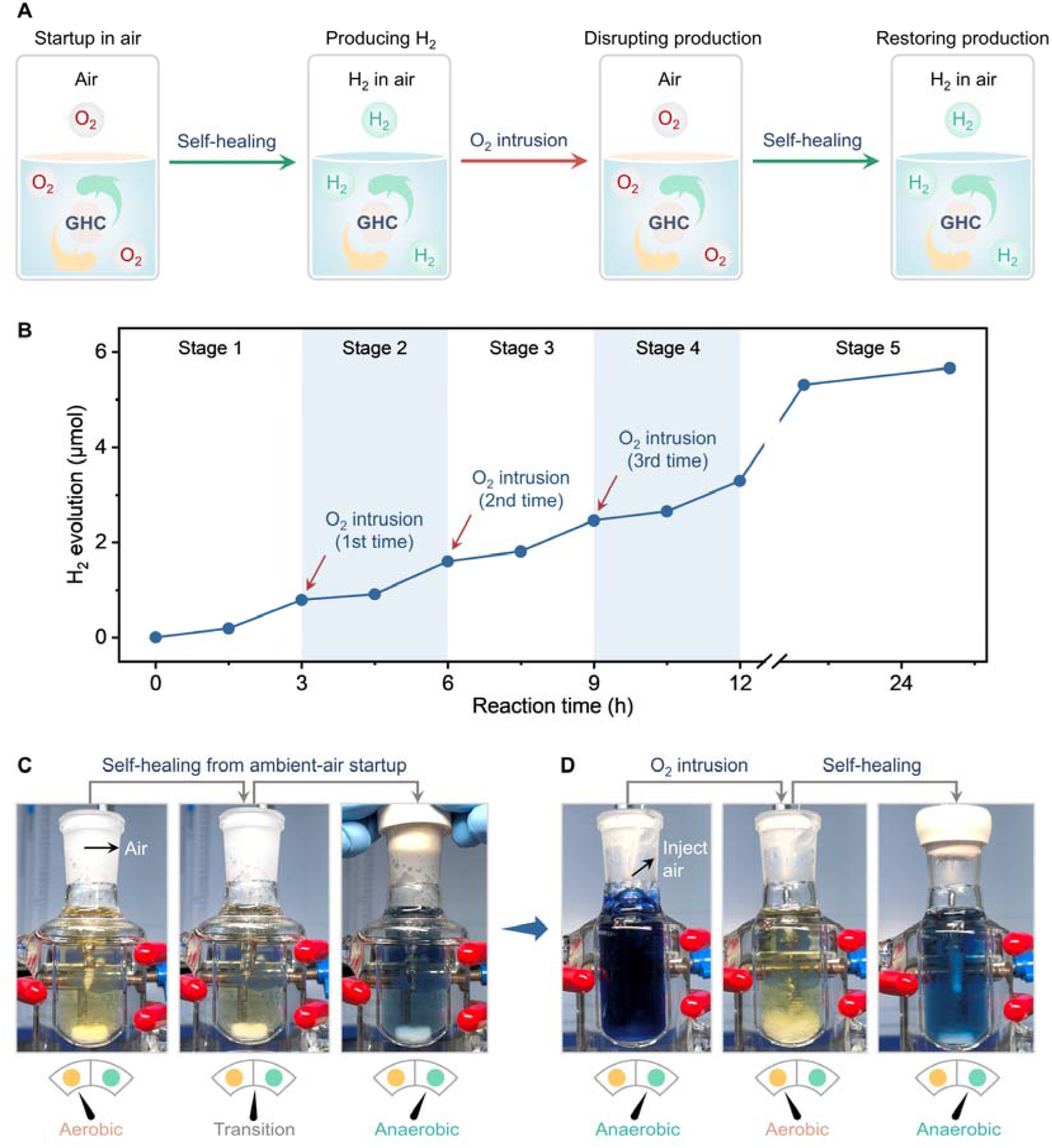
Self-healing from three-time repeated O_2_ intrusion. (**A**) Schematic of the self-healing process. (**B**) Time course of H_2_ evolution during ambient-air startup and three successive O_2_-intrusion events. Stage1 corresponded to ambient-air startup; stage 2-4 corresponded to recovery following the first, second, and third O_2_-intrusion events, respectively; stage 5 represented continuous operation for 12-25 h without further O_2_ intrusion. Data are mean ± SD from three technical replicates (n=3); error bars are obscured by the symbols. (**C**) Visual demonstration of the self-healing from ambient-air startup. Photographs were acquired at 30-s intervals. The complete process is shown in Video S1 (part 1). (**D**) Visual demonstration of self-healing from the first O_2_ intrusion. Images were acquired at 30- or 60-s intervals. The complete process including the second and third self-healing cycles are shown in Video S1 (parts 2-4).

We then injected air into the reaction solution to impose severe O_2_ intrusion. The O_2_ oxidizes the solution from blue to yellow, demonstrating disruption of the anaerobic state (Figure 3D). However, the GHC system gradually scavenged the introduced O_2_ after the reactor was resealed. Within approximately 20 s, the solution returned to the blue MV^•+^ state, indicating re-establishment of the anaerobic solution (Figure 3D), and H_2_ production subsequently resumed without addition of enzymes, mediator, reducing agent, or other intervention (Figure S10).

We performed two further O_2_-intrusion cycles. The same self-healing sequence recurred in both, with no noticeable loss of H_2_ productivity (Figure 3B; see Figure S11 for the comparative result). These results demonstrate that the GHC system can repeatedly establish the anaerobic H_2_-producing state and, importantly, the hydrogenase is well protected during the O_2_ intrusion.

### Coupling GHC with H2 fuel cell for electricity generation

Next, we tested the integration of the self-healing GHC system with an H_2_ fuel cell for electricity generation from glucose without anaerobic handling (Figure 4A). As photographed in Figure 4B, a 25-mL GHC reaction was coupled to an H_2_ fuel-cell stack through a gas pump. The reaction was initiated under air and the accumulated H_2_ was pumped to the fuel cell.

**Figure 4.**
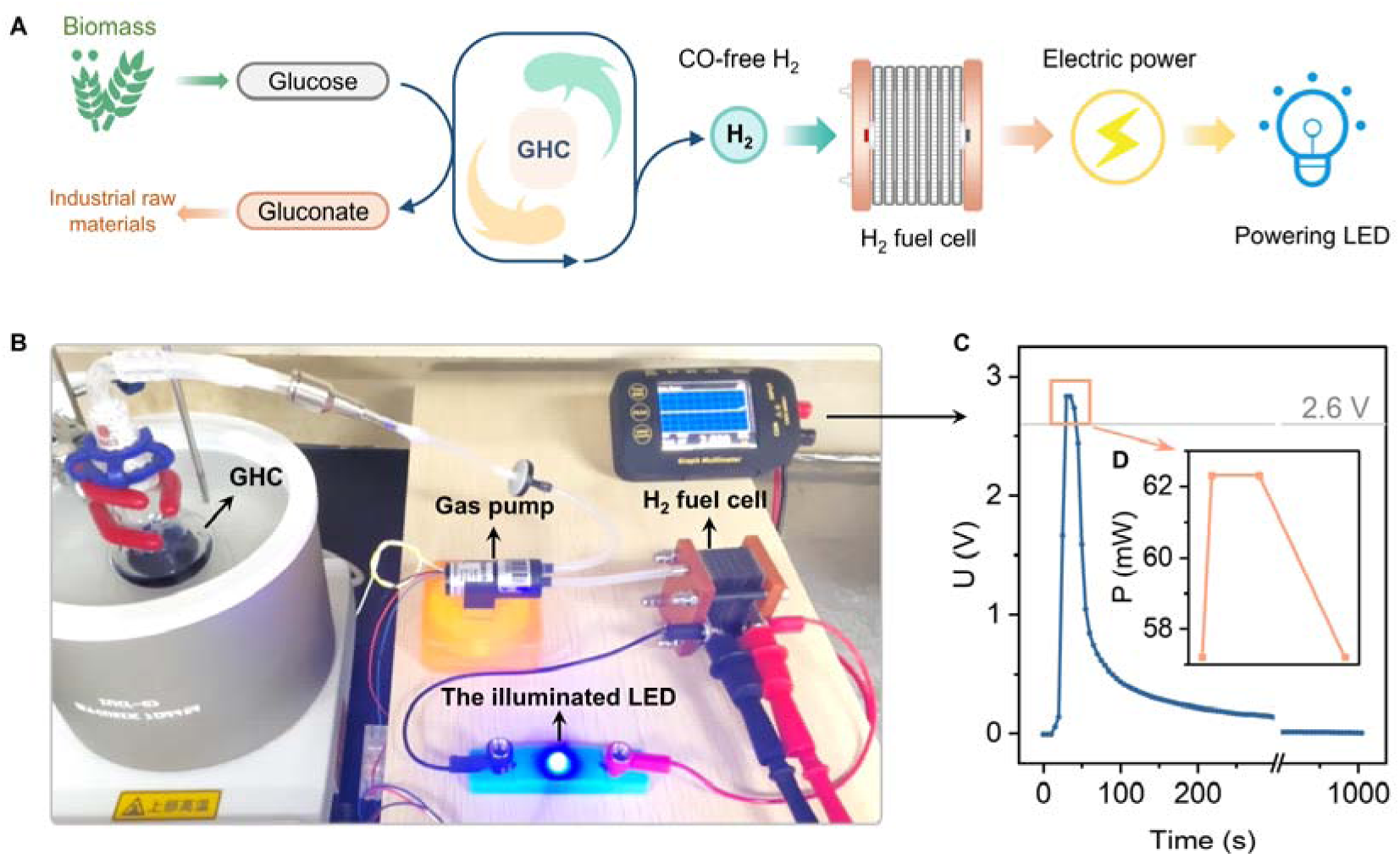
Electricity generation using the GHC system. (**A**) Schematic of an integrated GHC-H_2_ fuel cell system that converts glucose into electricity to power LEDs. (**B**) Photograph of a blue LED powered by an experimental setup. The GHC reaction was performed in a glass flask containing 25 mL solution and approximately 52 mL air headspace. A visual recording is provided in Video S2. (**C**) Time course of the output voltage of the fuel cell. The inset (**D**) shows the output-power profile during LED illumination.

Upon H_2_ delivery, the fuel-cell output voltage rapidly increased above 2.6 V, sufficient to illuminate a blue LED (Figure 4C). The integrated system reached a maximum output power of approximately 62.3 mW during illumination (Figure 4D). Because the GHC reaction does not generate CO as a byproduct, no additional CO-purification step was required before fuel-cell operation.^42^ These results demonstrate that the self-healing biological system allows practical applications of hydrogenases without the need for anaerobic operations.

## Discussion

O_2_-induced deactivation has long limited the practical deployment of hydrogenases. Here, we develop a self-healing strategy to overcome this problem by coupling O_2_ scavenging to H_2_ production at the reaction network. Thus, the burden of O_2_ tolerance shifts from the hydrogenase itself to the programmable systems. The GHC system, which implemented this strategy, can establish an anaerobic H_2_-production state from the ambient-air startup and reconstructs it after repeated O_2_ intrusion, without gloveboxes, inert-gas purging, or other anaerobic treatment.

The molecular basis of this strategy is the redirection of reducing equivalents from H_2_ production to O_2_ scavenging, allowing O_2_ consumption to outpace O_2_ replenishment. In the GHC system, this redirection is enabled by the dual activity of GOX, which uses O_2_ as the electron acceptor under aerobic conditions and uses MV^2+^ under anaerobic conditions. At a GOX loading of 10 mg/mL, the O_2_ consumption rate reaches approximately 1.3 mol L^−1^ min^−1^, far exceeding the estimated rate of O_2_ transfer from air into water, approximately 3.8×10^−6^ mol L^−1^ min^−1^ for a 5 mL liquid volume and a 1.8 cm^2^ air-liquid interface (see supporting information for the calculation). This large kinetic excess explains why an anaerobic bulk liquid can be maintained despite direct contact with air and why hydrogenase activity can be sustained without conventional anaerobic handling. Furthermore, the experiment of three-cycle reoxygenation demonstrates that the GHC system can repeatedly reconstruct the H_2_-production state after its disruption, distinguishing self-healing from one-time deoxygenation.

Importantly, the self-healing strategy is not restricted to the [NiFe]-hydrogenase PfuSHI. Any hydrogenase-based H_2_-production reaction can redirect reducing equivalents to rapid O_2_-scavenging reactions. In this work, we selected PfuSHI to build the GHC system because of its outstanding thermostability and well-established use in enzymatic H_2_ production.^24,43–47^ However, the reversible catalytic behavior and limited H_2_-evolution activity of PfuSHI constrain the overall H_2_ productivity of the system. These limitations also complicate continuous electricity generation when integrated with H_2_ fuel cells. Future efforts could focus on selecting hydrogenases with higher activity and greater bias toward H_2_ evolution, particularly [FeFe]-hydrogenases.

Overall, the self-healing strategy is realizable and provides a new route to overcome the O_2_ sensitivity of hydrogenases at the reaction-system level rather than the enzyme itself, which might unlock their high catalytic efficiency for practical energy applications.

## Materials and Methods

### Materials

Chemicals were purchased from Sigma-Aldrich, Sinopharm, Macklin, and Aladdin unless specified. Glucose oxidase (GOX) from *Aspergillus niger* was obtained from Macklin (G810483) and Sunson Enzymes (FDY-3504). Catalase from *A*. *niger* was obtained from Sunson Enzymes (FDY-3505).

### PfuSHI expression and purification

PfuSHI with a His-tag was expressed in the *Thermococcus kodakarensis* archaea.^41^ The pTE5 plasmid containing the genes encoding the four subunits of PfuSHI (KEGG PF0891-0894; see supporting information for the recombinant DNA sequence) was transformed into to *T. kodakarensis* TS559 strain. The resulting recombination strain was cultured in ASW-YT medium supplemented pyruvate at 85°C. Cells were harvested by centrifugation and either processed immediately or stored at −80°C until further use. Cell pellets were resuspended in sodium phosphate buffer and disrupted by ultrasonication or high-pressure homogenization. Cell debris was removed by centrifugation, and the resulting supernatant was subjected to Ni-affinity chromatography for purification (High Affinity Ni-Charged Resin FF, GenScript). Purified PfuSHI was stored under a N_2_ atmosphere at 4°C. SDS-PAGE analysis of the PfuSHI samples is shown in Figure S12.

### Assay of the GOX activity

All reactions in this study were carried out at atmospheric pressure. For proof-of-concept experiments in shown Figure 2B, the anaerobic activity of GOX was assayed at room temperature using a glovebox (COY Laboratory Products or MAWORDE) under an atmosphere of 97% N_2_ and 3% H_2_ or 100% N_2_. Absorbance measurements were performed using the EvolutionOne or GENESYS spectrophotometer (Thermo Scientific) with sealed quartz cuvettes (1-cm path length). The assay mixture contained 10 mM glucose, 2 mM BV^2+^, and 50 μg/mL GOX. Reactions lacking GOX, BV^2+^, or glucose were used as negative controls. The absorbance at 578 nm (A578) was monitored at room temperature. The formation of gluconate was confirmed by HPLC analysis (Figure S13).

For determination of the specific activity of GOX toward viologens, the assay mixture contained 100 mM glucose, 10 mM BV^2+^ or 75 mM MV^2+^, and 50 or 10 μg/mL GOX, respectively. The reactions were incubated at 50 °C, and A578 was continuously monitored for 5 min. The concentration of reduced viologen was calculated using a molar extinction coefficient (*ε*_578_) of 8.65 mM^−1^ cm^−1^ at 578 nm. The specific activity (S.a.; U/mg, where 1 U is defined as the amount of enzyme catalyzing the conversion of 1 μmol glucose per minute) was calculated from the initial rate according to the following equation, where *c*_GOX_ is the mass concentration of GOX:

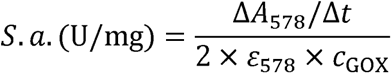

The native aerobic activity of GOX was determined using a coupled horseradish peroxidase (HRP) assay. The reaction mixture contained 100 mM glucose, 0.1 μg/mL GOX, 10 U/mL HRP, and 5 mM ABTS (CAS 30931-67-0) in 100 mM HEPES buffer (pH 7.5). The reactions were performed under air at 50 °C, and A405 was monitored continuously for 2 min. The concentration of H_2_O_2_ generated by GOX was determined from the increase in A405 using an apparent molar extinction coefficient (*ε*_405_) of 36.6 mM^−1^ cm^−1^, which was determined using H_2_O_2_ standards. The specific activity of GOX was calculated from the initial rate according to the following equation:

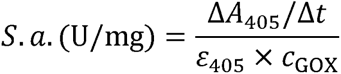

### Assay of the GOX-PfuSHI cascade

The GOX-PfuHSI cascade was evaluated under anaerobic conditions in seal vails with an N_2_ headspace using a MAWORDE glovebox (100% N_2_). For proof-of-concept experiments in Figure 2E, the reaction mixture (200 μL) contained 100 mM glucose, 75 mM MV^2+^, 10 mg/mL GOX, and 0.1 mg/mL PfuSHI in 100 mM HEPES buffer (pH 7.5). The reactions were performed in 5-mL penicillin bottles and incubated at 50 °C for 16 h. Reactions lacking either GOX or PfuSHI were used as negative controls. The headspace was analyzed by GC. For time-course analysis in Figure 2F, the reaction mixture (200 μL) contained 100 mM glucose, 75 mM MV^2+^, 10 mg/mL GOX, and 0.3 mg/mL PfuSHI, in 250 mM HEPES buffer (pH 7.5). The reactions were performed in 20-mL penicillin bottles and incubated at 75 °C for 2, 6, 12, 24, or 48 h. The headspace was analyzed by GC. Details of the GC measurement and the associated H_2_ quantification method are described in the supporting information.

### Assay of the GHC system

For the proof-of-concept experiment of GOX-CAT cascade shown in Figure 2H, the reaction mixture (3 mL) contained 100 mM glucose, 10 mg/mL GOX, 20 mM MV^2+^, and 0.1 mg/mL CAT in 100 mM HEPES buffer (pH 7.5). The reaction was performed in an open glass tube (diameter 1.5 cm) exposed to air, without degassing of reagents. The reaction mixture incubated statically at room temperature.

For proof-of-concept experiments of the GHC system shown in Figure 2I, the reaction mixture (0.8 mL) contained 100 mM glucose, 75 mM MV^2+^, 10 mg/mL GOX, 0.1 mg/mL PfuSHI, and 0.1 mg/mL CAT in 100 mM HEPES buffer (pH 7.5). The reactions were performed in sealed 2-mL vails with an air headspace, without degassing of reagents. The reaction mixture incubated statically at 55 °C for 1, 2, or 3 h. The headspace was analyzed by GC as previously described.

For the example experiment shown in Figure 1B, the reaction mixture (5 mL) contained 500 mM glucose, 75 mM MV^2+^, 10 mg/mL GOX, 0.1 mg/mL PfuSHI, and 0.1 mg/mL CAT in 800 mM HEPES buffer (pH 7.5). The reactions were performed in 10-mL penicillin bottles with an air headspace, without degassing of reagents. The reaction mixture incubated statically at 55 °C for 12 h. The headspace was analyzed by GC as previously described.

For the experiment demonstrating the repeated self-healing shown in Figure 3, the reaction mixture (10 mL) contained 500 mM glucose, 75 mM MV^2+^, 10 mg/mL GOX, 0.1 mg/mL PfuSHI, and 0.1 mg/mL CAT in 800 mM HEPES buffer (pH 7.5). The reactions were performed in a jacketed glass reactor (total volume, 21 mL) sealed with a rubber stopper, with an air headspace and without degassing of reagents. The reaction mixture incubated at 55 °C with magnetic stirring at approximately 1,000 rpm. At the indicated time points, gas samples were withdrawn from the headspace and analyzed by GC as previously described. For O_2_ infusion, the rubber stopper was removed, and a needle connected to an air pump was inserted into the bottom of the reaction mixture. Air was continuously introduced at a flow rate of approximately 4.5 L/min for 1-2 min, resulting in a visible color change of the reaction mixture from blue to yellow. See Video S1 for a recording of the above process.

### Setup of the GHC system coupled to H_2_ fuel cell

For the LED-lighting experiment in Figure 4, the GHC reaction mixture (25 mL) contained 500 mM glucose, 75 mM MV^2+^, 10 mg/mL GOX, 0.1 mg/mL PfuSHI (in cell lysate supernatant), and 0.1 mg/mL CAT in 800 mM HEPES buffer (pH 7.5). The reaction was performed in 50-mL round-bottom flask with an air headspace, without degassing of reagents. The flask was connected to an H_2_ fuel-cell stack using PU and silicone tubing and a gas pump (MGV0024-2D2, Haixun, Chengdu, China). The fuel-cell stack was a self-breathing type, with O_2_ supplied directly from the atmosphere (see Figure S14 for its nominal specifications). The positive and negative terminals of the fuel-cell stack were connected to a blue LED to form a closed electrical circuit, while an electronic voltmeter was connected in parallel to monitor the output voltage. Before initiating the GHC reaction, the gas line was closed with a clamp. Within the first 10 min of the reaction, an air pump was switched on to evacuate part of the air and generate a negative pressure to facilitate H_2_ evolution, while the residual air was scavenged by the GHC via self-healing. The GHC reactor was incubated in an oil bath at 55 °C for 6 h, followed by incubation at 75 °C for 10 h. After H_2_ accumulation, the gas line was opened and the pump was switched on to deliver the generated H_2_ to the fuel-cell stack. See Video S2 for a recording of the above process. The output power was calculated according to the following equation:

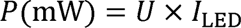

where *U* denotes the real-time output voltage measured by the voltmeter and *I*_LED_ is the current flowing through the LED during illumination. This expression assumes a constant equivalent resistance for the LED. *I*_LED_ was taken as 22 mA (average value), based on measurements at applied voltages of 2.8-3.2 V.

## Acknowledgments

This study was supported by the National Key Research and Development Program of China (Grant No. 2022YFA0912000). We thank Dr. Jifu Duan et al. from Ruhr University Bochum and Prof. Huijie Pan from Nanjing University for scientific discussion. Zhenyu Zhai thanks Prof. Quanshun Li from Jilin University for early research training, during which he learned the technique of employing oxidases to scavenge O_2_.

## Author Contributions

Conceptualization: Z.Z., Y.-H.P.J.Z; Methodology: Z.Z., H.Z., Z.S., Z.N., Y.L; Investigation: Z.Z., H.Z., W.S; Visualization: Z.Z., Y.Z.; Supervision: Y.-H.P.J.Z.; Funding acquisition: Y.-H.P.J.Z., Y.Z.; Writing—original draft: Z.Z.; Writing—review & editing: Y.-H.P.J.Z.

